# DuoPro: a patch-based hierarchical model for inter-protein contact prediction

**DOI:** 10.64898/2026.12.27.776990

**Authors:** Yangcan Guo, Yijun Liu, Xin Shu, Zhenhai Li

## Abstract

Protein–protein interactions (PPIs) are essential for many biological processes. Although many protein interaction pairs have been detected experimentally, the structures of their complexes often remain unknown. Constructing the residue–residue contact map between interacting protein pairs is crucial for modelling the structures of protein complexes, identifying the PPI interface, and understanding the mechanisms underlying PPIs. Advances in deep learning have accelerated the development of contact map prediction methods. However, it is still challenging to accurately predict the contact maps owing to the substantial imbalance between contacting and non-contacting residue pairs. Herein, we present DuoPro, a deep learning model that mitigates this imbalance through patch-based sampling. By integrating hierarchical information exchange with a two-stage curriculum learning strategy, DuoPro captures local interaction features while preserving global structural context. DuoPro was benchmarked against state-of-the-art methods on Test270, a self-curated dataset, and a dataset of dimeric targets from CASP13 through CASP16. DuoPro outperformed the competing methods on both datasets, demonstrating its ability to recover inter-protein contacts missed by advanced structure prediction models.

## Introduction

Protein–protein interactions (PPIs) are involved in nearly all biological processes, including gene expression, immune responses, and signal transduction, and are fundamental to maintaining normal cellular function^1,2^. Accurately predicting PPIs and inter-protein residue–residue contact maps is essential for understanding molecular mechanisms underlying protein interaction, identifying drug targets, and guiding drug design^2^. In particular, contact maps directly encode spatial proximity between residues in a protein complex, providing valuable clues for identifying binding interfaces, modeling complex structures, and analyzing protein function. Researchers often derive inter-protein contact maps from structures resolved using experimental techniques^3,4^ such as X-ray crystallography, nuclear magnetic resonance (NMR), and cryo-electron microscopy (cryo-EM). Because these approaches are costly, time-consuming, and technically demanding, the development of efficient and reliable computational prediction methods is highly desirable.

Early methods for inter-protein contact prediction mainly relied on co-evolutionary analysis, which infers contacts from correlated mutations in multiple sequence alignments^5–7^. Their performance is significantly weakened when paired homologous sequences are scarce, particularly for heteromeric complexes. To overcome the drawback, deep learning methods have since incorporated diverse sequence and structural features to improve the performance. DeepHomo^8^ focused on homomeric complexes, while CDpred^9^ enabled unified prediction of homomeric and heteromeric contacts. Furthermore, recent approaches leverage protein language models (PLMs) to extract informative sequence representations. PLMGraph-Inter^10^ combines PLM embeddings with structural geometry and graph neural networks. DeepInter^11^ uses triangle-aware attention to model dependencies among residue pairs and promote geometric consistency. PPLM^12^ jointly encodes protein pairs to capture cross-protein sequence information. These advances have improved contact-map prediction and interface-residue identification.

However, the current protein contact prediction tools^8,13–15^ still face difficulties^8–16^ in accurately predicting the contact map of protein pairs, especially heterodimeric interactions^9,11,14,17^, suggesting these models have not fully extracted the information hidden behind the protein sequence, structure, and coevolution. The good performance on homodimeric interactions may benefit from possible C2 symmetry^18^, which produces a transpose-symmetric contact map. Carefully examining the architectures of the state-of-the-art models, we believe they share a common weakness in preparing the training data. Inter-protein contacts typically constitute only a small fraction of all possible inter-chain residue pairs, resulting in substantial class imbalance. Nevertheless, most state-of-the-art contact prediction models simultaneously process sequence, structure, and other features of both full-length protein chains^8–15^. Consequently, informative interaction patterns may be obscured by the overwhelming abundance of noncontacting residue pairs, potentially reducing the effective signal-to-noise ratio during training, particularly for cases with small interaction interfaces.

In this work, we present DuoPro, a patch-based hierarchical model for PPI contact map prediction. Inspired by MaSIF^19^, which predicts protein and other biomolecule interactions, we divided each protein structure into fixed-size patches. Both the structural and sequential representations were embedded in the patches. Patches falling on the interface significantly elevate the signal-to-noise ratio. We then built a hierarchical attention-based deep learning model, where the patch-level and full protein-level data were incorporated to predict the patch–patch interaction contact map. Scanning through the entire protein with patches, one can construct the protein–protein contact map by averaging the overlapping patch–patch contact maps. We used a curriculum learning strategy in which the model was trained first on interface patches with contact-enriched interaction information and then on patches from the entire protein to fine-tune the model, eventually optimizing the PPI prediction model. The PPI model was benchmarked against state-of-the-art models using our self-curated dataset and the CASP dimeric dataset. On both datasets, DuoPro outperformed other models in the task of contact map prediction.

## Results

### Training datasets and features

We collected dimer structures from the Protein Data Bank and filtered them for sequence and structural redundancy using a sequence identity threshold of 50% and a multimer TM-score threshold of 0.8. The resulting dataset contained 5,635 complexes. The Test270 set comprises the 270 most recently released dimers (196 homodimers and 74 heterodimers) after sequence- and structure-level redundancy reduction (see Methods). From the remaining 5,365 complexes, 5,078 and 287 samples were randomly selected for training and validation, respectively. To further benchmark DuoPro against other state-of-the-art models, we compiled dimeric structures from CASP13–CASP16^20^, forming the CASP58 dataset with 38 homodimers and 20 heterodimers.

In our framework, sequence, structural and physicochemical features are extracted from each full chain and assigned to residues or residue pairs (Fig. 1A). Multiple protein language models were used to extract the protein information^21–24^. Full-chain sequence representations were obtained by ESMC^24^. The structure embeddings were acquired by ESM-IF^23^. The intra- and inter-protein co-evolutionary embeddings are derived by ESM-MSA-1b^22^ using both single-chain and paired multiple sequence alignments (MSAs). The structural descriptors, such as solvent-accessible surface area, intra-chain residue distances, and relative orientation/dihedral angles, were obtained from the experimentally determined protein bound complex and assigned to the residue or residue pair accordingly (see Methods for details). The physicochemical properties including hydrophobicity and physiological formal charge determined by the residue type are assigned to the residues. The inter-protein residue-level distance maps were calculated from a predicted complex structure. During training and validation, the ESMFold2^24^ predicted complex structures were used exclusively for its balance between precision and efficiency. During testing, we evaluated DuoPro using the ESMFold2-predicted structure, the DMFold-predicted structure, or the best model in terms of ipTM. The corresponding results are referred to as DuoPro-ESM, DuoPro-DM, and DuoPro, respectively.

**Figure 1.**
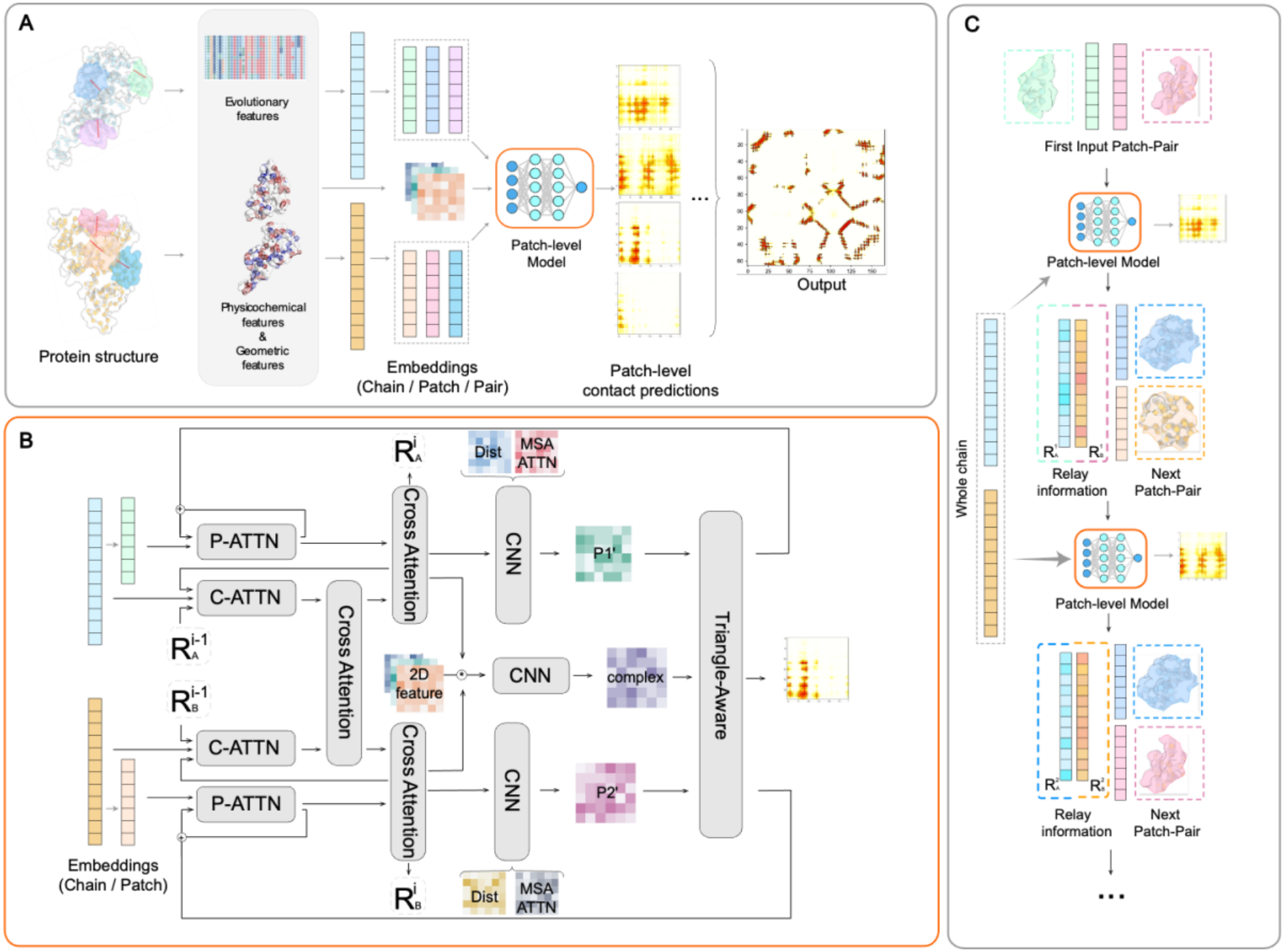
DuoPro feature extraction, patch-pair contact prediction, and whole-chain relay inference. **A.** Overview of DuoPro feature extraction. **B.** Overview of the patch-level residue contact prediction network. **C.** Illustration of relay inference.

### Patch-based model architecture

Then the full protein is partitioned into patches with the following strategy. First, candidate center residues are selected along the protein sequence at a fixed interval of *M* (termed the stride *M*); centered on each residue, its *N*–1 nearest residues in the same chain are grouped together to form an *N*-residue patch. A set of patches covering the entire protein is obtained by traversing all the center residues. The patch-level representations inherit the residue and residue pair embeddings from the full protein representation (see Methods for details). The conventional full-chain contact predictors^9–11,14^ that do not incorporate explicit negative patch pairs may suffer from poorly defined interface boundaries and have difficulty distinguishing the interface from the non-interface. In contrast, in our model, patches located at the binding interface carry rich interaction information, whereas patch pairs far from the interface with few or no contacts can serve as negative samples, which are crucial for delineating the decisive boundary of interaction features. These representations are then fed into a deep learning model to predict patch-level contact maps. Eventually, the inter-protein contact map is reconstructed by averaging the predicted scores across all patch-level contact maps for each residue pair.

The environment surrounding an interface can impose steric constraints and influence electrostatic interactions. Binding can also be affected by a conformational change at a distant site^25^. A model focusing solely on a patch misses the neighboring and global structural and physicochemical context. Therefore, to achieve fine-grained local interface modeling while preserving global context, we propose a hierarchical attention network (Fig. 1B), in which the patch and full-chain representations are integrated. In short, the local and global representations are respectively fed to two parallel encoding branches. A multi-head self-attention encoder (P-ATTN) is employed in the patch branch to capture local information, while an analogous self-attention module (C-ATTN) is used to encode the information of the entire chain. Afterwards, the information in full-chain representations from two proteins is exchanged via bidirectional cross-attention, allowing each chain to incorporate information from its partner. Subsequently, two cross-attention modules enable bidirectional information communication between local and global representations. Besides, a specially designed relay mechanism is introduced to pass information across patches and further strengthen the hierarchical communication (Fig. 1C and Methods).

To better incorporate global structural context into patch-level contact prediction, we developed a triangle-aware module that updates inter-chain patch–patch representations using both intra- and inter-chain patch–full-chain representations. For each residue pair within a patch pair, the module incorporates information from a third residue, which can be any residue along either full chain. This design allows residues outside the current patches to contribute to contact prediction while limiting the size of the updated patch–patch representation (see details in Supplementary Methods).

### Curriculum learning improves full-chain contact prediction

Curriculum learning, in which a model is trained on easier tasks before moving to more challenging ones, has been shown to accelerate convergence in reinforcement learning^26,27^. The patch-based representation enables us to adopt a curriculum learning strategy for model training. To this end, we constructed two patch-pair datasets: an interface dataset and a full-chain dataset (Fig. 2A). For the interface dataset, patches centered on selected interface residues were generated and paired across the two protein chains. For the full-chain dataset, patches centered on every tenth residue of each chain were generated and paired in the same manner. The interface patches contain a higher proportion of interface residues with rich interchain contacts than the full-chain patches (Fig. 2B, C), thereby alleviating class imbalance and potentially facilitating the learning of inter-protein contact patterns. Accordingly, we designed a two-stage curriculum learning strategy, in which the model is first trained on the interface dataset (Stage 1) and subsequently fine-tuned on the full-chain dataset (Stage 2).

**Figure 2.**
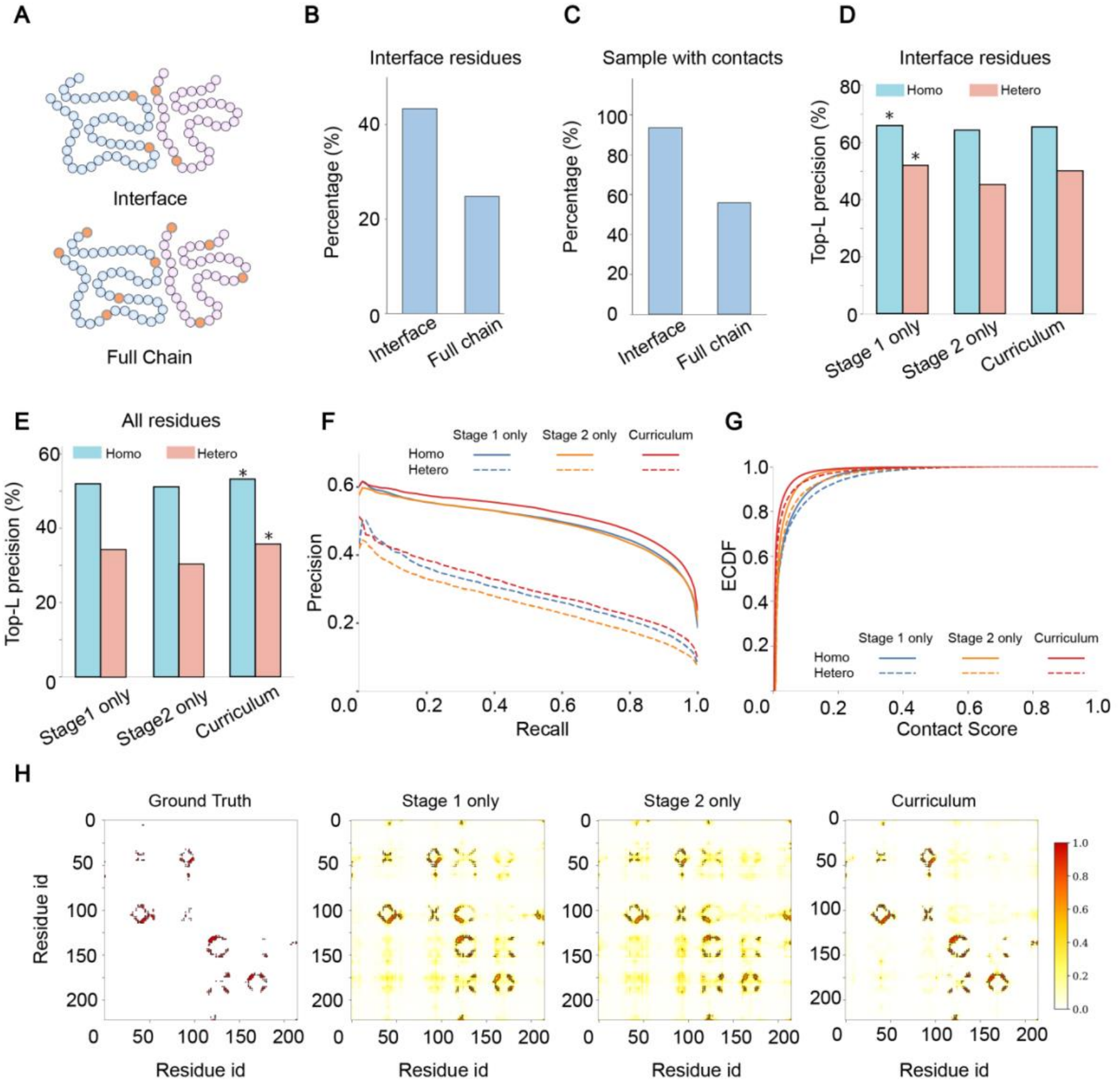
Evaluation of curriculum learning on contact prediction. **A.** Illustration of patch-center residue selection in the interface and full chain datasets. The interface dataset selects patches centered around interface regions, whereas the full chain dataset samples candidate patches along the entire chain at a fixed stride. **B.** Proportion of interface residues among all residues in the full-chain and interface datasets. **C.** Proportion of patch pairs containing true interchain contacts in full-chain and interface datasets. **D.** Top-L precision on the subset of interface residue pairs in Test270 for the three training strategies. **E.** Top-L precision on all residue pairs in Test270 for the three training strategies. Asterisks mark the highest value for each category. **F.** Precision–Recall curves over all residue pairs. **G.** Empirical cumulative distribution function (ECDF) of the model-predicted contact probabilities for non-interface residue pairs. **H.** Ground-truth contact map and predictions from the different training strategies for a representative complex (PDB id: 10BT).

The model was trained on interface data (Stage 1 only), on full-chain data (Stage 2 only), and with a curriculum learning strategy, and was then evaluated on the interface subset and full chains of the Test270 dataset. The validation on the interface subset showed that the Stage 1-only model and the curriculum learning model achieved comparable performance across most metrics, with a slight advantage for the Stage 1-only model. Both strategies generally outperformed Stage 2-only training (Fig. 2D and Supplementary Fig. S1). On full chains, curriculum learning yielded the best results for most metrics (Fig. 2E,F and Supplementary Fig. S2). This demonstrates that the contact-enriched interface dataset enables the model to get a better understanding of the interaction and that the patches outside the interface may provide additional constraints to learn the boundary of the interface.

To investigate how curriculum learning suppresses predicted probabilities for negative residue pairs, empirical cumulative distribution functions (ECDFs) of the predicted contact probabilities on non-interface residue pairs were calculated (Fig. 2G). A more rapid increase in the ECDF at low probabilities indicates that a larger proportion of non-interface residue pairs are assigned low contact probabilities. Among the three training strategies, curriculum learning exhibited the strongest suppression of background scores, followed by Stage 2-only and Stage 1-only training. Compared with Stage 1-only training, the leftward shift of the ECDF curve of curriculum learning may be attributed to the increased exposure to non-interface residue pairs during Stage 2 training. Interestingly, curriculum learning also suppressed background scores more effectively than Stage 2-only training, suggesting that initial training on contact-enriched patches may facilitate subsequent discrimination between interface and non-interface regions. Together, these results suggest that curriculum learning enhances full-chain contact prediction by suppressing background predictions while largely preserving the ability to discriminate contacts within the interface.

In addition, we carefully examined the contact maps predicted by the models trained with different strategies and compared them with the ground truth (Fig. 2H). As expected, the model trained with interface data only lacked an understanding of the non-interface region, while the model trained with full-chain data only suffered from a challenging task from the very beginning. In both cases, the predicted contact maps show relatively more noise beyond the interaction interface (middle panels in Fig. 2H). In contrast, the curriculum-trained model exhibited an outstanding ability to capture the interacting residue pairs with little noise (right panel in Fig. 2H).

### DuoPro outperforms other state-of-the-art contact prediction models

To benchmark DuoPro against state-of-the-art methods for contact map prediction, we evaluated DuoPro, four contact map prediction models (CDpred^9^, DeepInter^11^, PLMGraph-Inter^10^, and PPLM-contact^12^), and two structure prediction models^16,24,28–30^ (ESMFold2^24^ and AlphaFold3^29^) on the Test270 dataset. We ran all models locally except AlphaFold3, which we accessed remotely. Since the DMFold prediction efficiency is relatively low, we only tested the DuoPro-ESM model, which incorporates the ESMFold2-predicted complex structure. At least one of the four dedicated contact predictors failed on 11 complexes. We therefore restricted the comparison in Fig. 3A to the 259 complexes (186 homodimers and 73 heterodimers) for which all methods returned predictions. Notably, we filtered for redundancy within the DuoPro dataset, whereas the extent of overlap between Test270 and the training sets of other methods remains unknown. Therefore, DuoPro-ESM may experience a possible inherent disadvantage. In terms of Top-L precision, DuoPro-ESM outperformed all four state-of-the-art contact prediction models by large margins, particularly for heterodimers (>10% for homodimers and >40% for heterodimers, Fig. 3A). DuoPro-ESM also achieved a higher Top-L precision than both ESMFold2 and AlphaFold3 in the task of contact map prediction (Fig. 3A). In addition, the advantage of DuoPro-ESM over all the other techniques is largely maintained in the Top-K evaluation with K in the range from 1 to 100 (Supplementary Fig. S3).

**Figure 3.**
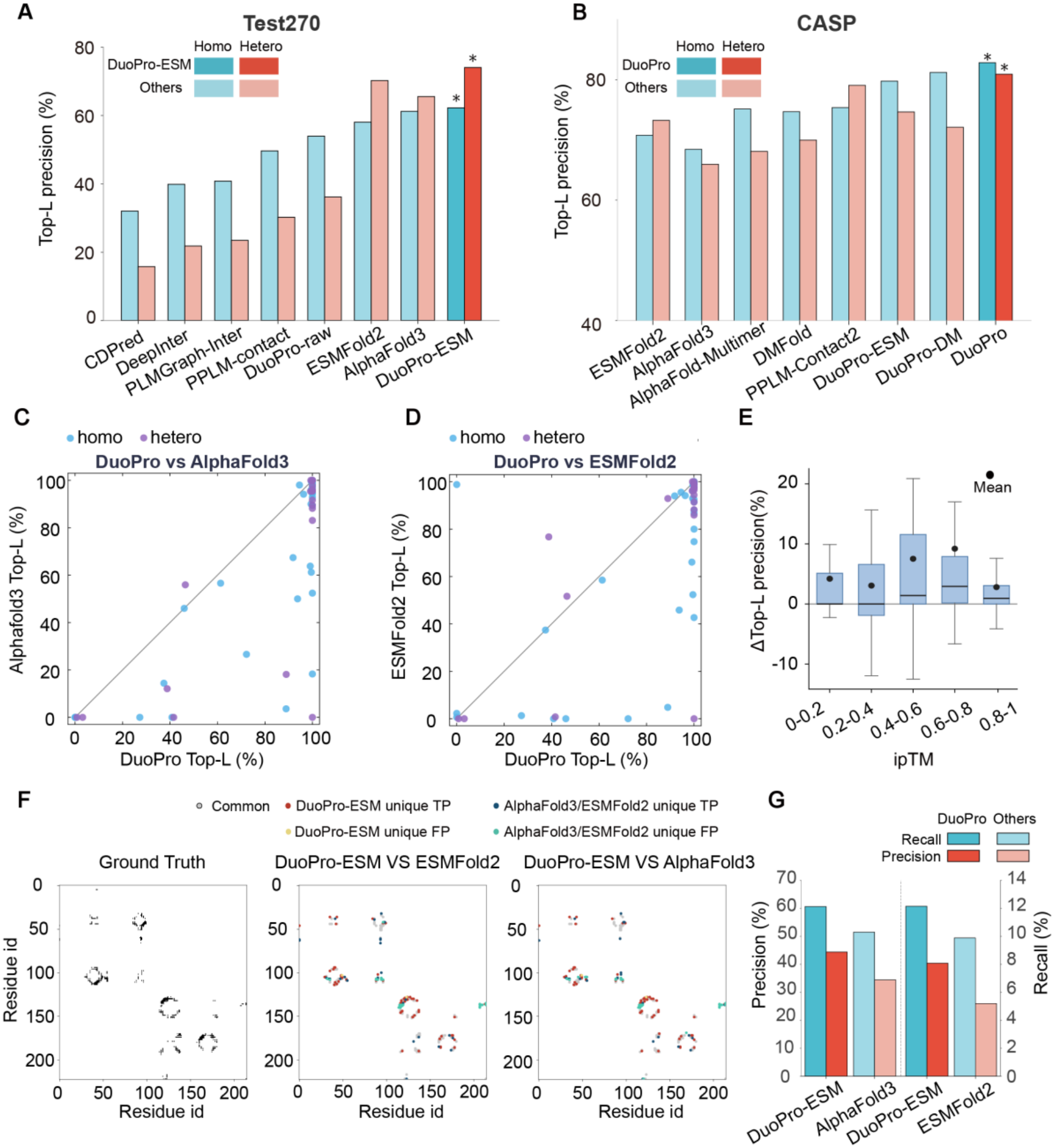
Performance of DuoPro on contact map prediction. **A.** Top-L precision of the evaluated methods on Test270 dataset, including sequence-based baselines, DuoPro-raw, ESMFold2, AlphaFold3, and the DuoPro-ESM model. Blue and red indicate homodimers and heterodimers, respectively; darker shades highlight DuoPro, and asterisks mark the highest values. **B.** Comparison of Top-L precision for comparable models and the DuoPro models on the shared CASP samples. **C, D.** Per-sample scatter plots comparing the Top-L precision of DuoPro with that of ESMFold2 on CASP58 dataset (**C**) and AlphaFold3 (**D**). The diagonal line indicates equal performance. **E.** Distribution of the Top-L difference between DuoPro-ESM and ESMFold2 in the merged dataset, stratified by ESMFold2 ipTM. Boxplots show the distribution, black dots indicate the mean, and horizontal lines indicate the median. The lower and upper edges of each box mark the 25th (Q1) and 75th (Q3) percentiles, respectively. Whiskers extend to the most extreme observations within 1.5 times the interquartile range (IQR; Q3 − Q1) below Q1 and above Q3. **F.** Ground-truth contact map for the 10BT complex and contact-map comparisons between DuoPro-ESM and ESMFold2 or AlphaFold3. Colors distinguish common contacts, true-positive (TP) and false-positive (FP) contacts unique to DuoPro, and TP and FP contacts unique to the comparator. **G.** Comparison of average precision and recall for method-specific unique contacts among the Top-L highest-scoring predictions by DuoPro-ESM, AlphaFold3, and ESMFold2 in the merged dataset.

We further evaluated DuoPro on CASP58 against ESMFold2, AlphaFold3, AlphaFold-Multimer, DMFold, and PPLM-Contact2 (Fig. 3B). Both ESMFold2 and DMFold were used to predict the complex structures for these 58 samples. Accordingly, we evaluated DuoPro with the ESMFold2-predicted structure, the DMFold-predicted structure, or the best predicted structure in terms of ipTM as input and obtained assessments of DuoPro-ESM, DuoPro-DM, and DuoPro. According to the Top-L precision, the three DuoPro variants ranked in the top three in predicting homodimer contact maps with large margins over ∼5%. For heterodimer prediction, PPLM-Contact2 showed astoundingly good performance, and both DuoPro-DM and DuoPro-ESM fell behind PPLM-Contact2. However, with the better predicted structure with the higher ipTM as input for our model, DuoPro outperformed PPLM-Contact2 with an advantage of ∼2% (Fig. 3B).

A head-to-head comparison was done between DuoPro and AlphaFold3/ESMFold2 on the CASP58 (Fig. 3C, D). In the scatter plots, most complexes fall below the diagonal, particularly densely in the right axis, suggesting a prominent contact map prediction capability. In addition, the head-to-head comparisons between DuoPro-ESM and AlphaFold3/ESMFold2 on Test270 show a clear edge of DuoPro-ESM over the other contact map prediction models, including CDpred, DeepInter, PLMGraph, and PPLM (Supplementary Fig. S3). The comparison with both structure prediction models showed enhanced performance for DuoPro-ESM in most of the samples on Test270 and CASP58, respectively (Supplementary Figs. S3 and S4).

To better understand how DuoPro-ESM improves the prediction compared to ESMFold2, we classified the Test270 and CASP58 combined dataset into several groups according to the ipTM from ESMFold2, and compared the Top-L precision of DuoPro-ESM and ESMFold2 (Fig. 3E). In the high-confidence regime (ipTM ≥ 0.8; 170 complexes), ESMFold2 reached a mean Top-L precision of ∼90%, leaving limited room for further improvement. Thus, DuoPro showed an increase of only ∼3% in Top-L precision. Conversely, in the low-confidence regime (ipTM < 0.4; 70 complexes), However, ESMFold2 provided a poor prediction in structure, which may mislead DuoPro in contact map prediction. Consequently, DuoPro-ESM struggled to recover accurate contacts and improved contact map prediction by only ∼4%. In contrast, with an acceptable structure prediction confidence by ESMFold2 (ipTM in the range of 0.4∼0.8, 88 complexes), the contact map predicted by ESMFold2 showed a relative low Top-L precision, leaving considerable room for improvement. DuoPro-ESM significantly improved the contact map prediction by increasing Top-L precision by ∼8%.

DuoPro-ESM modestly improved the contact map prediction capability from structure prediction models. To locate the differences in the predicted contact map, we carefully examined the predicted contact maps. The majority of the contact residues were identified by all three models (gray dots in Fig. 3F). Some residue pairs were exclusively identified by a single model (colored dots in Fig. 3F). In the representative structure, besides the 155 commonly identified true positive (TP) residue pairs, DuoPro-ESM uniquely pinpointed 58 TP residue pairs, which substantially outperformed AlphaFold3 with 27 TP residue pairs and ESMFold2 with 30 TP residue pairs. On the other hand, DuoPro-ESM mispredicted only 2 false positive (FP) residue pairs, while AlphaFold3 and ESMFold2 found 33 and 30 FP residue pairs, suggesting DuoPro-ESM markedly suppressed mislabeling the negative pairs compared to other models. To quantitatively validate the improvement by DuoPro-ESM, we defined unique precision as the ratio of unique TP to the sum of unique TP and unique FP, and unique recall as the ratio of unique TP to the sum of unique TP and unique FN. On Test270, CASP58, and the combined dataset, DuoPro-ESM showed clear improvement compared to both AlphaFold3 and ESMFold2 (Fig. 3G).

To evaluate the contribution of predicted inter-chain distance maps, an ablation study was carried out. As the contact map prediction performances of those structure prediction models, AlphaFold3 and ESMFold2, are closest to that of DuoPro, we expect the distance map of residues may contribute significantly more than other information. Therefore, we removed the ESMFold2-predicted distance map from the original model and obtained the DuoPro-raw model (Fig. 3A). Although the Top-L precision significantly decreased relative to that of DuoPro-ESM, DuoPro-raw still exhibited the strongest performance in the contact map prediction task compared to all the state-of-the-art contact prediction models, including CDpred, DeepInter, PLMGraph-Inter, and PPLM-contact, with an advantage of at least 4% in Top-L precision. The head-to-head comparisons to all four state-of-the-art contact prediction models further corroborated this trend (Fig. S4). In addition, the Top-k precision curves showed that DuoPro-raw achieved the highest precision with k in the entire range from 1 to 100.

### Ablation analysis shows the contributions of language model embeddings, structure and physicochemical features

To better understand how other inputs of DuoPro contribute to contact prediction, we further removed each individual input on the basis of DuoPro-raw. The ablated models were trained with the same training procedure and evaluated on the same Test270 dataset (Fig. 4). According to Top-L precision and AUPRC, the protein language model ESMC information contributes the most to DuoPro-raw, after which the physicochemical information and the structural information make moderate contributions to heterodimer and homodimer prediction, respectively. It’s noteworthy that removing the pairMSA from DuoPro-raw had a negligible or mild influence on contact map prediction for homodimers or heterodimers, respectively, which suggests DuoPro might be able to work without paired MSA.

**Figure 4.**
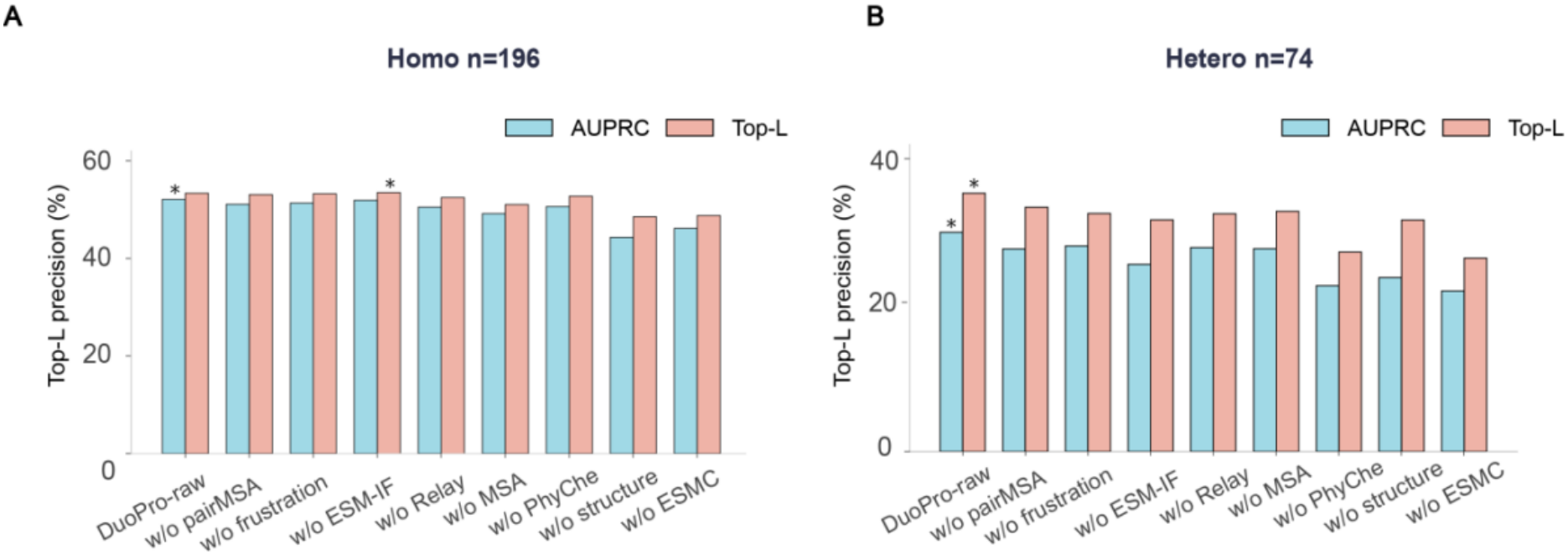
Ablation analysis of DuoPro-raw on the Test270 dataset. **A, B.** Top-L precision and AUPRC of homodimers (n = 196)(**A**) and heterodimers (n = 74)(**B**). DuoPro is compared with variants excluding pairMSA, frustration, ESM-IF, Relay, MSA, PhyChe, structural, or ESMC features.

### Effect of patch size on contact prediction

To investigate the sensitivity of model performance to patch size, we subsequently trained seven variants of DuoPro-raw with seven different patch sizes, from 30 residues to 256 residues, and evaluated them on Test270. Intriguingly, neither the smallest nor the largest patch size gave the best performance. Instead, the patch size with 100 residues achieved the best performance across nearly all the evaluation metrics (Fig. 5A and Fig. S5). Precision–recall (PR) curves further showed that this configuration maintained higher precision over a broad recall range. These results suggest that an intermediate patch size provides a favorable balance between interfacial enrichment and the preservation of structural context (Fig. 5B).

**Figure 5.**
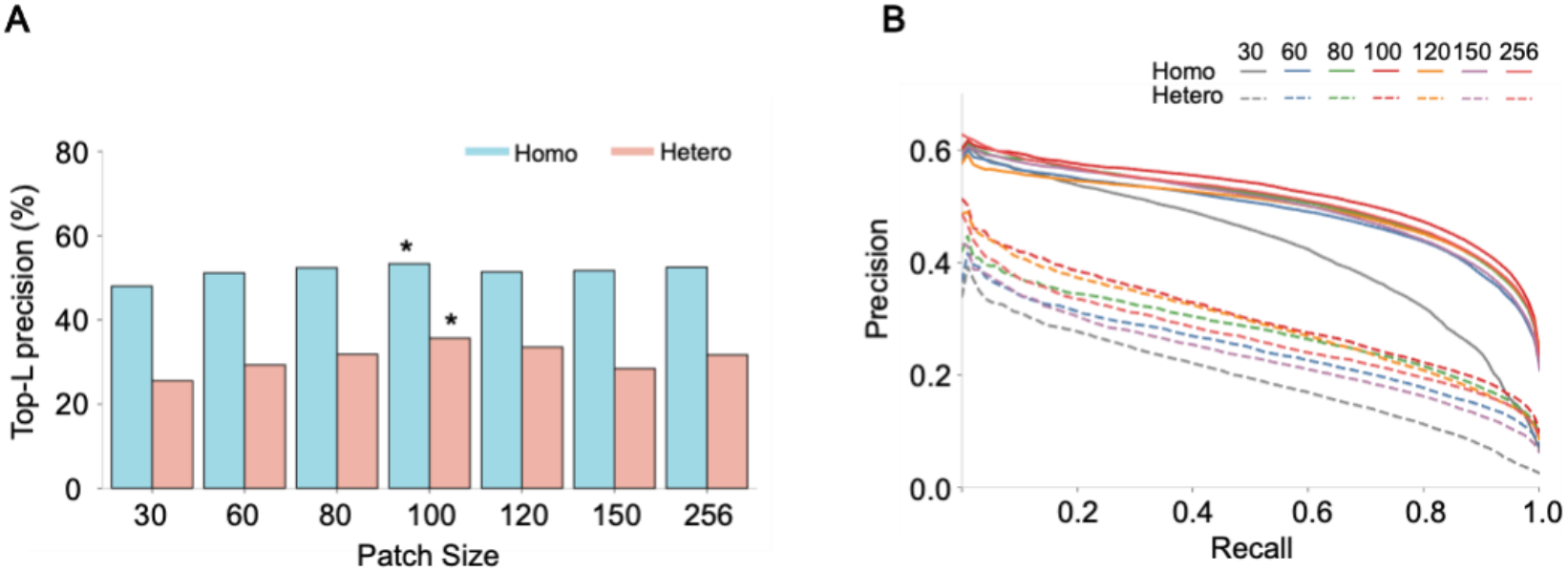
Effect of patch size analysis of DuoPro-raw on Test270. **A.** Top-L precision with different patch sizes. **B.** Precision–Recall curves for different patch sizes.

## Discussion

One of the central difficulties of inter-protein contact prediction is that interfaces occupy only a small fraction of a protein surface. This imbalance makes it difficult to rank contacts across a complex. DuoPro therefore addresses the task with a hierarchical model incorporating both patch-level and full-chain information. Contact-enriched patches with relatively balanced information facilitate the interaction feature learning, while the full-chain encoder defines the boundary of the interface and suppresses the non-contacting background. The cross-attention network and triangle updates pass information between the patch and the full chain. The relay mechanism further enables the communication between patches.

Reducing the patch size can increase the effective signal-to-noise ratio. However, smaller patches also exclude structural context from the rest of the protein. Regions surrounding or distant from the binding interface can influence or regulate protein binding. For instance, the metalloprotease ADAMTS13 interacts with its substrate, von Willebrand factor (VWF), through binding sites in its N-terminal region. However, its C-terminal CUB domains can interact with the N-terminal spacer domain, thereby autoinhibiting ADAMTS13–VWF binding^31,32^. Similarly, the binding of the intracellular adaptor protein talin to the cytoplasmic tail of the integrin β subunit can induce integrin activation, substantially enhancing ligand binding through its extracellular domain^33,34^. In addition, smaller patches require a greater number of patches to cover the entire protein, making the reconstruction of the full contact map more challenging. Therefore, an optimal patch size may exist for the current architecture. Our patch-size sensitivity analysis suggests that a patch size of 100 residues provides the best overall performance among the sizes examined. However, the current model adopts a uniform patch size despite considerable variations in protein molecular weight and PPI interface area. A uniform patch size is unlikely to be optimal across diverse proteins and interaction interfaces. Future studies should therefore explore and optimize adaptive patch sizes that account for variations in protein size and interface area.

In addition to alleviating class imbalance in the training data, patch-based partitioning enables the sequential introduction of interface-enriched and full-chain data, allowing the model to first learn interfacial features and subsequently distinguish interface from non-interface regions. Our results demonstrate that this curriculum learning strategy effectively improves prediction performance in terms of both precision and recall, showing the strongest ability to recognize local contacts and rank contact pairs. In future work, model performance may be further improved by integrating adaptive patch sizing with more refined curriculum learning strategies.

Even without incorporating distance maps derived from predicted complex structures, DuoPro-raw outperformed existing dedicated contact prediction methods, suggesting that the proposed framework contributes substantially to the predictive performance of DuoPro. Incorporating predicted inter-chain distance maps further improved contact prediction, particularly for heterodimers. Interestingly, the improvement of DuoPro-ESM over ESMFold2 was most pronounced for complexes with intermediate structure prediction confidence (Fig. 3E). One possible explanation is that, for complexes with intermediate prediction confidence, the predicted structures may approximately capture the location of the binding interface while retaining considerable inaccuracies in individual residue–residue contacts. Under these circumstances, the additional geometric, physicochemical, and evolutionary information incorporated into DuoPro may facilitate the identification of correct contacts. For high-confidence predictions, the already high contact prediction accuracy leaves limited room for further improvement. Conversely, for low-confidence predictions, substantial inaccuracies in the predicted complex structures may compromise the reliability of the input distance maps, limiting the improvement achievable by DuoPro. The higher precision and recall of contacts uniquely predicted by DuoPro-ESM (Fig. 3F,G) further suggest that DuoPro can identify genuine contacts missed by structure prediction methods.

Rather than directly predicting the full inter-protein contact map, DuoPro predicts patch-level contact maps and subsequently integrates them to reconstruct the full contact map. This architecture substantially reduces the amount of data processed simultaneously compared with full-chain contact prediction, potentially enabling DuoPro to predict contacts between large proteins even on GPUs with limited memory. However, because DuoPro uses the protein language model ESM-MSA-1b to extract coevolutionary information, the maximum combined sequence length of protein pairs that DuoPro can accommodate remains constrained by the input length limit of ESM-MSA-1b. In addition, DuoPro relies on static structural representations of the interacting proteins. Under physiological conditions, flexible proteins may undergo substantial conformational changes upon binding to their partners. In such cases, static structural representations may inadequately capture the conformations relevant to binding, potentially compromising contact prediction accuracy. Future work will therefore focus on incorporating protein conformational dynamics into DuoPro to improve its predictive performance for flexible protein complexes.

## Conclusion

We developed DuoPro, a patch-based hierarchical network for inter-protein contact prediction that integrates local interfacial features with global structural context. Combined with two-stage curriculum learning, this architecture alleviates class imbalance and facilitates the discrimination of interfacial contacts from background residue pairs. Even without predicted complex distance maps, DuoPro-raw outperformed existing dedicated contact prediction methods. Incorporating predicted complex structures further improved predictive performance, enabling DuoPro to outperform both dedicated contact predictors and state-of-the-art structure prediction models. These findings highlight the potential of patch-based hierarchical modeling for inter-protein contact prediction and demonstrate the complementary value of dedicated contact prediction methods in the era of advanced protein structure prediction.

## Methods

### Dataset preparation

#### Training dataset preparation

To construct non-redundant datasets for protein–protein interaction (PPI) prediction, we retrieved experimentally determined protein dimers (two protein polymer entities) deposited in the Protein Data Bank (PDB)^35^ before June 25, 2026, with a resolution ≤ 3.0 Å, single-chain lengths ≤ 600 residues, and total lengths < 1,024 residues. An inter-chain contact is a residue pair with a distance between heavy atoms below 8 Å. The residues in the contact are considered interface residues. A complex with fewer than 10 contacting residue pairs was excluded. Monomeric FASTA sequences were clustered using CD-HIT^36^ at 50% sequence identity, and redundancy was removed from the PPI pairs by treating unordered cluster pairs, (cluster_a, cluster_b) and (cluster_b, cluster_a), as equivalent and retaining one representative complex per pair.

The retained PDB complex structures were further filtered for structural completeness and interface consistency. The resolved sequence length in each experimental structure was required to be ≥ 85% of its corresponding FASTA sequence length, and complexes with < 10 inter-protein residue contacts (heavy-atom distance < 8 Å) were excluded. Complexes with mismatched residues on the binding interface were removed by comparing the structure-derived sequence of a continuous interface segment with the corresponding FASTA sequence.

To further reduce structural redundancy, we clustered the remaining complexes using Foldseek-Multimer^37^. For each pair of complexes, two TM-scores were calculated by normalizing the structural alignment against the respective lengths of the two complexes. To avoid overestimating the structural similarity between complexes of substantially different sizes, we used the lower of the two TM-scores as the similarity measure for clustering, with a threshold of 0.8. Within each cluster, we retained the complex with the largest number of inter-chain residue–residue contacts as the representative. Finally, complexes were sorted by PDB release date: the 270 most recent complexes (196 homodimers, 74 heterodimers) formed the independent test set, 199 homodimers and 88 heterodimers were randomly sampled from the remainder for validation, and the remaining 5,078 complexes (4,100 homodimers, 978 heterodimers) constituted the training set.

#### Interface and full-chain patch-pair dataset

To build the patch-pair dataset, we first picked center residues for the patches. A certain stride, *N*_stride_, was used to minimize the overlap of different patches. Each center residue, together with its *N*–1 spatially nearest residues in the same chain, forms a patch containing *N* residues. The patch with the center lying in the interface is considered a positive one. Otherwise, it is a negative patch. To build the interface patch-pair dataset, we picked the center residues exclusively from the interface with a minimum sequence separation of seven residues (*N*_stride_=7). All possible combinations of positive patches from the two chains were then generated. If the number of positive patch pairs in a dimeric complex is no more than 5, this complex is excluded prior to removing sequence redundancy.

For the full-chain dataset, patch centers were selected every 10 residues along each chain, starting from the first residue, irrespective of their location relative to the binding interface. Patches were constructed as described above, and all possible inter-chain patch pairs were generated without redundancy removal or negative patch supplementation.

To prevent larger complexes or interfaces from disproportionately influencing model training, the same number of patch pairs was randomly sampled from each complex in every training epoch (two in stage 1 and five in stage 2). If the number of positive patch pairs in a complex was less than 20, negative patch pairs were added to the interface dataset. For validation, 20 patch pairs were randomly selected per complex and held fixed throughout training.

The model was first trained on the contact-enriched interface dataset and subsequently fine-tuned on the full-chain dataset to approximate the distribution encountered during inference. A stride of 15 residues was adopted for both Test270 and CASP58, as smaller strides yielded only marginal improvements in prediction accuracy at substantially higher computational cost (Supplementary Information).

#### Input feature preparation

##### MSA Generation

To obtain evolutionary information, the amino acid sequence of each protein chain is first extracted from the corresponding PDB file. Single-chain multiple sequence alignments (MSAs) in A3M format are generated by searching UniRef30_2021_03^38,39^, the Uniclust30 database release distributed under the UniRef30 name, with HHblits^40^ (-n 3 -cov 40 -id 99). These MSAs are then supplemented by an additional MMseqs2^41^ (version 18.8cc5c) search against UniRef90^38^, using a sensitivity of 7.5, an E-value threshold of 0.1, at most 10,000 hits per query and 2 iterations, and non-redundant hits are merged into the UniRef30 alignments. To construct inter-chain 2D co-evolutionary features, the two single-chain MSAs are paired following the protocol of Si and Yan (2022) and Yan (2024)^42,43^ (https://github.com/ChengfeiYan/PPI_MSA-taxonomy_rank), which matches homologous sequences across chains according to taxonomic rank to yield the paired MSA^5–7^. Within each shared TaxID, the sequences of each chain are sorted in descending order by the number of alignment positions matching the query sequence of that chain, and the sorted sequences are paired by rank. No additional tie-break is specified when sequences have the same number of matches to the query. Homodimers are paired by this same procedure, with no separate homodimer rule. When the single-chain MSAs of the two chains are identical, each retained homolog is paired with the same homolog on the other chain, concatenating two copies of that homolog. Sequences without a TaxID are not included in the pairing.

##### One-dimensional features

Residue-level 1D features are formed by concatenating physicochemical, evolutionary, sequence, and monomer structural descriptors. *Physicochemical features (3D):* Hydrophobicity and formal charge at pH 7 are assigned using the Kyte–Doolittle^44^ hydropathy scale (1D) and standard residue formal charges (1D), respectively. Relative solvent accessibility (RSA, 1D) is computed as the Shrake–Rupley^45^ solvent-accessible surface area (SASA) divided by the maximum SASA of the corresponding residue type. *Evolutionary features (788D):* Each single-chain MSA is processed with hhmake^46^ to obtain a 20-dimensional position-specific scoring matrix (PSSM). In parallel, the MSA is redundancy-filtered with hhfilter^46^, subsampled to at most 512 sequences, and fed into ESM-MSA-1b^22^ (esm_msa1b_t12_100M) to extract 768-dimensional residue embeddings. *Sequence features (2,560D):* The full-chain amino acid sequence is passed through ESMC-6B^24^, taking the final-layer 2,560-dimensional per-residue representations. *Monomer structural features (515D):* The monomer backbone coordinates are encoded by ESM-IF^23^ to yield 512-dimensional inverse-folding embeddings. In addition, frustratometeR^47^ is used to evaluate monomer energetic frustration, taking the per-residue fractions of highly, neutrally, and minimally frustrated contacts as a 3-dimensional feature.

##### Two-dimensional features

We construct pairwise (2D) features separately for residue pairs within the same chain (intra-chain) and for residue pairs across the two chains (inter-chain). These features are combined with the residue-level (1D) features to describe each residue pair.

##### Intra-chain 2D features

The evolutionary and geometric information was included in the intra-chain 2D features for residue pairs within the same chain. The evolutionary block contains 146 channels. The first two come from CCMpred^48^: direct information (DI) and the average product correction (APC). The other 144 are row-attention maps from all 12 layers × 12 heads of ESM-MSA-1b^22^, giving 12 × 12 = 144 attention maps. The geometric block contains nine channels and is computed from the coordinate ***r_β_*** of a virtual *C_β_* atom^28,49^, which is reconstructed from the backbone *N*, *C_α_*, and *C* coordinates as follows.

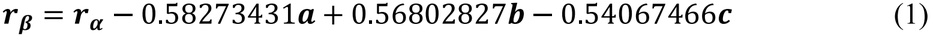

where ***b*** and ***c*** are the vectors from *N* to *C_α_* and *C_α_* to *C* , respectively, and ***a*** is the cross product of ***b*** and ***c***.

For each residue pair (*i,j*), we characterized the backbone geometry with four types of measurements. The distance *d_ij_* was measured between the two virtual C*_β_* atoms. The angles *φ_ij_* and *φ_ji_* were defined by *C_α,i_*-*C_β,i_*-*C_β,j_* and *C_α,j_*-*C_β,j_*-*C_β,i_*, respectively. The dihedral angle *ω_ij_* was defined by the four atoms *C_α,i_*-*C_β,i_*-*C_β,j_*-*C_α,j_* and the dihedral angles *θ_ij_* and *θ_ji_* were defined by *N_i_*-*C_α,i_*-*C_β,i_*-*C_β,j_* and *N_j_*-*C_α,j_*-*C_β,j_*-*C_β,i_*, respectively. Together, these measurements were encoded into nine geometric channels shown below,

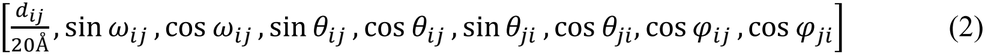

All nine channels are set to zero when *d_ij_*>20Å or *i*=*j*. In addition, the minimum heavy-atom distance between each pair of residues within the same chain was encoded using 64 radial basis functions (RBFs) with centers uniformly distributed between 2 and 22 Å.

##### Inter-chain 2D features

Four types of information were included in the inter-chain 2D features for residue pairs from different chains, including the ESMFold2-predicted residue-residue distances (64 channels), the evolutionary block (146 channels), the physicochemical block (4 channels), and shape-complementarity (9 channels).

The full DuoPro model incorporated inter-chain *C_α_* distances calculated from complex structures predicted by ESMFold2^24^. These distances were further encoded using 64 radial basis functions and passed to the inter-chain 2D features. The DuoPro-raw model removed the predicted distance information from the inter-chain features.

As in the intra-chain 2D features, the inter-chain evolutionary block incorporates the DI and APC obtained by CCMpred^48^ (2D) from two chains, and the inter-chain off-diagonal blocks of the row-attention maps from all 12 layers × 12 heads of ESM-MSA-1b^22^.

Hydrophobic and electrostatic complementarity were incorporated in the physicochemical block. They are based on the Kyte–Doolittle^44^ hydrophobicity *h* and the formal charge *q* at pH 7. The hydrophobic complementarity index ( HCI ) and the charge complementarity index (CCI) of each inter-chain residue pair were defined as:

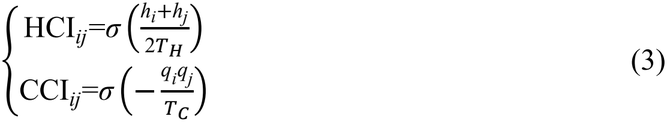

where *σ* is the sigmoid function. The temperature parameters *T_H_* and *T_C_* were set to 1.5 and 0.5, respectively. HCI and CCI are sigmoid-transformed pair features.

Besides, the neighboring hydrophobicity *h̃_I_* and charge *q̃_I_* were calculated from Gaussian-weighted averaging of hydrophobicity and charge of surrounding residues with a Gaussian width of 4 Å. The weight was calculated from the distance between *C_β_* (*C_α_* for glycine). Residues at distances beyond 8Å were ignored in calculating the neighboring properties. With the neighboring hydrophobicity and charge, the neighboring hydrophobic complementarity index (HC̃I) and the charge complementarity index (CC̃I) of each individual residue were calculated by Eq. (3) with the temperature parameters and set to 0.8 and 0.3, respectively. Residue-level HCI and CCI, together with the neighborhood HC̃I and CC̃I, were encoded as the four channels of the physicochemical block. The solvent-accessible surface (SAS) of each protein chain was generated as a triangular mesh using EDTSurf^50,51^. To characterize protein surface geometry at multiple spatial scales, we computed the signed mean curvature measure at each surface vertex using trimesh^52^ by integrating curvature contributions within spheres of radii 3, 5, 7, 9 and 11 Å centered at that vertex. For each residue, curvature values were then averaged over all surface vertices within 3 Å of any of its atoms, separately for each integration radius. The resulting residue-level curvature features, *Ĥ_i|r_* (*r*=3, 5, 7, 9, 11Å), were independently standardized using Z-score normalization. For each integration radius (*r*), the curvature complementarity between residues (*i*) and (*j*) from different protein chains was calculated as follows and incorporated into the first five channels of the geometric block.

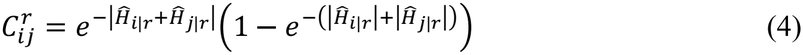

The extent to which each residue was buried below the surface was also quantified by EDTSurf^50,51^ and embedded in the last four channels of the geometric block. The residue depths of two residues from both chains (*d_I_* and *d_j_*) were obtained with EDTSurf^50,51^. In addition, the distances of both the backbone atoms (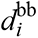 and 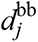) and the heavy atoms (averaged if several; C*_α_* for glycine) at the distal end of the side chain (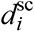 and 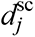) to the nearest protein surface mesh vertex were calculated. The following four measurements were defined as follows.

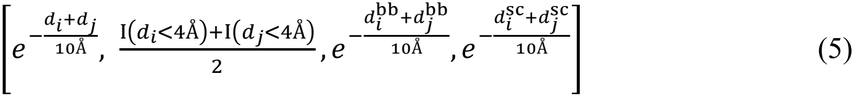

where I represents the indicator function, which equals 1 if the condition inside the parentheses is satisfied, and 0 otherwise. These measurements were then passed to the last four channels of the geometric block.

### Relay Mechanism

After each patch pair was processed, the updated full-chain representations were detached from the computational graph and propagated to the next patch pair. At each subsequent step, the current full-chain representations were integrated with those propagated from the preceding step through pre-normalized multi-head cross-attention with residual connections in each encoder layer. This operation was omitted for the first patch pair, and the relay state was reset for each new complex.

During training, patch pairs were randomly sampled for each complex at each epoch and processed in the order in which they were sampled. During inference, patch pairs were processed in a fixed order.

### Implementation of the patch-chain triangle-aware module

The patch–chain triangle-aware module is applied on five pairwise representations: one patch–patch representation, two intra-chain patch–chain representations, and two inter-chain patch–chain representations as follows, 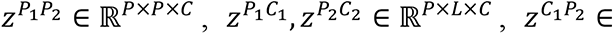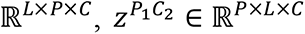 where *P*_1_ and *P*_2_ indicate two patches, and *C*_1_ and *C*_2_ denote their corresponding chains. *P* and *L* are the patch size and padded full-chain length. *C* is the number of feature channels, which is 256 in our model. Padded residues are masked. Each triangle-aware layer comprises four sequential operations. During triangle multiplication, the relationship between residues *i* and *j* in the two patches is updated by combining their respective relationships with a third residue *k*, which can be located anywhere along either full chain. This operation can be conceptually expressed as

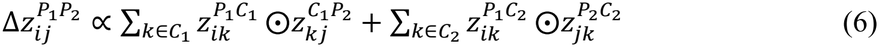

where ⊙ denotes element-wise multiplication. For simplicity, linear projections, gating, normalization, and residual connections are omitted.

Triangle cross-attention further incorporates the intra-chain structural environment of each patch residue. Subsequently, triangle self-attention integrates inter-chain residue-pair information, with attention logits modulated by a Gaussian function of the intra-chain distance (*σ_d_*=8 Å). Finally, a transition block transforms the updated pairwise features through a residual feedforward network.

### Ablation Study

DuoPro-raw served as the baseline for all ablation experiments. In the experiment, each variant excluded a single feature group or module to assess its contribution to prediction performance, with all the other training conditions maintained.

The w/o pairMSA variant excluded inter-chain CCMpred and paired MSA attention features, whereas w/o MSA excluded all MSA-derived features, including PSSMs, ESM-MSA-1b embeddings, and intra- and inter-chain CCMpred and MSA attention features. The w/o frustration, w/o ESM-IF, and w/o ESMC variants excluded residue-level energetic frustration features, ESM-IF embeddings, and ESMC-6B embeddings, respectively.

The w/o PhyChe variant excluded hydrophobicity- and charge-related features at both residue and inter-chain levels. The w/o structure variant excluded residue-residue distance features, intra-chain geometric features, RSA, ASA, residue depth and shape complementarity features. The w/o Relay variant disabled patch information transfer between successive patch pairs.

### Implementation and training

DuoPro was trained using the focal loss^53^, with class weights *α* of 0.75 for contacts and 0.25 for non-contacts and a focusing parameter γ of 1.5. Inter-chain minimum heavy-atom distances between 6 and 10 Å were linearly mapped to continuous contact labels *y* decreasing from 1 to 0. Distances below 6 Å and above 10 Å were assigned labels of 1 and 0, respectively. With the predicted contact probability *p*, the loss is calculated as follows.

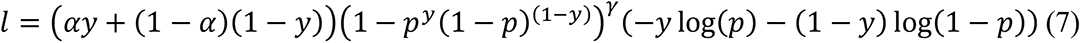

This loss is averaged over the valid residue pairs of each patch pair and then over samples in the batch; padded positions are omitted. Training was performed with PyTorch v2.9.0 on four NVIDIA 5090 GPUs using the AdamW^54^ optimizer. In stage 1, the initial learning rate was set to 1.5 × 10⁻⁴ and decreased to 1 × 10⁻⁶ over 60 epochs using cosine annealing. Early stopping was applied if the best F1 score (threshold 0.5) did not improve for 10 consecutive epochs. The weight decay was 0.02, dropout was 0.2, and the global batch size was 8 (2 per GPU × 4 GPUs). For each pair of chains, two patch pairs were randomly sampled for training in each epoch. In stage 2, the initial learning rate was set to 1 × 10⁻⁴ and decreased to a minimum of 1 × 10⁻⁶ over 20 epochs using cosine annealing. The same early-stopping criterion was applied, and five patch pairs were randomly sampled for training per pair of protein chains in each epoch. All other hyperparameters were kept the same as in stage 1.

An inter-chain contact is defined as a pair of residues whose minimum heavy-atom distance is below 8 Å^11,14^. For structure predictors, contact maps were derived from predicted complex structures using the same 8 Å cutoff for the minimum inter-chain heavy-atom distance. Contact residue pairs were ranked in ascending order of this distance. Top-L precision was calculated as the fraction of true contacts among the L highest-ranked residue pairs, where L denotes the length of the shorter chain. Top-K precision was calculated as the fraction of true contacts among the K highest-ranked residue pairs. For interface-only evaluation, ranking was restricted to residue pairs in which both residues belonged to the native interface. AUPRC was estimated using a histogram-based approximation of average precision, then averaged across complexes equally.

## Notes

### Competing Interest Statement

The authors have declared no competing interest.

### Funding

- National Natural Science Foundation of China: 12572359, 12272216

