## Supplementary Materials for "DuoPro: a patch-based hierarchical model for inter-protein contact prediction"

[†]Corresponding authors: lizhshu@shu.edu.cn


**This PDF file includes:**

Supplementary Methods
Figures S1 to S5

### Supplementary Methods

#### Implementation of the patch-chain triangle-aware module

To incorporate global structural context into patch-level contact prediction, we developed a triangle-aware module that updates the inter-chain patch–patch representation using both intra- and inter-chain patch–full-chain representations. For each residue pair ($i$, $j$) within a patch pair, a third residue $k$ from either full chain contributes to the update. This design allows residues outside the current patches to influence contact prediction while limiting the size of the representation being updated.

The patch–chain triangle-aware module is applied on five pairwise representations: one patch–patch representation, two intra-chain patch–chain representations, and two inter-chain patch–chain representations as follows, $z^{P_1P_2} \in \mathbb{R}^{P \times P \times C}$, $z^{P_1C_1}, z^{P_2C_2} \in \mathbb{R}^{P \times L \times C}$, $z^{C_1P_2} \in \mathbb{R}^{L \times P \times C}$, $z^{P_1C_2} \in \mathbb{R}^{P \times L \times C}$, where $P_1$ and $P_2$ indicate two patches, and $C_1$ and $C_2$ denote their corresponding chains. $P$ and $L$ are the patch size and padded full-chain length. $C$ is the number of feature channels, which is 256 in our model. Padded residues are masked. Each triangle-aware layer comprises four sequential operations: triangle multiplication, triangle cross-attention, distance-modulated triangle self-attention, and a transition block. The first three operations are performed in both chain directions using independent parameters. For simplicity, we describe the operations in the chain-1 direction below.

*Triangle multiplication*: Triangle multiplication combines the intra-chain relationship between residues $i$ and $k$ with the inter-chain relationship between residues $k$ and $j$ to update the relationship between residues $i$ and $j$. The two representations are independently projected and gated as below,

$$
\begin{aligned}
a_{ik} &= W_a^c \bar{z}_{ik}^{P_1C_1} \odot \sigma\left(W_a^g \bar{z}_{ik}^{P_1C_1}\right) \\
b_{kj} &= m_k^{(1)} W_b^c \bar{z}_{kj}^{C_1P_2} \odot \sigma\left(W_b^g \bar{z}_{kj}^{C_1P_2}\right)
\end{aligned}
\tag{1}
$$

Their element-wise products are summed over all valid residues $k$ in chain 1 to update the patch–patch representation:

$$
z_{ij}^{P_1P_2} \leftarrow z_{ij}^{P_1P_2} + \text{Dropout}\left\{ W_o^{\text{mul}} \left[ \text{LN}\left( \sum_{k=1}^{L} a_{ik} \odot b_{kj} \right) \right] \odot \sigma\left( W_g^{\text{mul}} \bar{z}_{ij}^{P_1P_2} \right) \right\}
\tag{2}
$$

where $\bar{z} = \text{LN}(z)$ denotes the layer-normalized representation, $W_o^{\text{mul}}$ and $W_g^{\text{mul}}$ denote learnable linear transformations for multiplication, $\sigma$ denotes the sigmoid function, $\odot$ denotes element-wise multiplication, and $m_k^{(1)} \in \{0,1\}$ is the validity mask for residue k in chain-1.

The updated $z^{P_1P_2}$ replaces the corresponding rows of $z^{C_1P_2}$ to maintain consistency between the two representations. In the opposite direction, triangle multiplication combines $z_{jk}^{P_2C_2}$ and $z_{ik}^{P_1C_2}$ over all valid residues $k$ in chain 2. The resulting $z^{P_1P_2}$ replaces the corresponding columns of $z^{P_1C_2}$.

*Triangle cross-attention*: Triangle cross-attention incorporates the intra-chain structural environment of each patch residue into its inter-chain pairwise representation. For each residue pair $(i,j)$, $z_{ij}^{P_1P_2}$ serves as the query, while $z_{ik}^{P_1C_1}$ provides the keys and values over all residues $k$ in chain 1. For attention head $h$, the attention weights are calculated as

$$
\begin{aligned}
q_{ij}^{(h)} &= W_Q^{(h)} \bar{z}_{ij}^{P_1P_2} \\
k_{ik}^{(h)} &= W_K^{(h)} \bar{z}_{ik}^{P_1C_1} \\
v_{ik}^{(h)} &= W_V^{(h)} \bar{z}_{ik}^{P_1C_1} \\
\alpha_{ijk}^{(h)} &= \text{softmax}_k \left( \frac{\left(q_{ij}^{(h)}\right)^{\text{T}} k_{ik}^{(h)}}{\sqrt{d_h}} + M_k^{(1)} \right)
\end{aligned}
\tag{3}
$$

The weighted values are concatenated across attention heads, gated, and incorporated into the patch–patch representation through a residual connection:

$$
z_{ij}^{P_1P_2} \leftarrow z_{ij}^{P_1P_2} + \text{Dropout} \left\{ W_o^{\text{cross}} \left[ \begin{matrix} H \\ \parallel \\ h=1 \end{matrix} \left( \sum_{k=1}^{L} \alpha_{ijk}^{(h)} v_{ik}^{(h)} \right) \odot \sigma \left( W_g^{\text{cross}} \bar{z}_{ij}^{P_1P_2} \right) \right] \right\}
\tag{4}
$$

where $H=4$ is the number of attention heads, $d_h=32$ is the dimension of each head, and $\parallel$ denotes concatenation. The additive mask $M_k^{(1)}$ is set to 0 for valid residues and $-10^4$ for padded residues. In the opposite direction, $z_{jk}^{P_2C_2}$ provides the keys and values.

*Distance-modulated triangle self-attention*: Triangle self-attention updates the relationship between residues $i$ and $j$ by incorporating the inter-chain relationships between residue $i$ and all residues $k$ in chain 2.

$$
\begin{aligned}
\tilde{q}_{ij}^{(h)} &= \widetilde{W}_Q^{(h)} \bar{z}_{ij}^{P_1P_2} \\
\tilde{k}_{ik}^{(h)} &= \widetilde{W}_K^{(h)} \bar{z}_{ik}^{P_1C_2} \\
\tilde{v}_{ik}^{(h)} &= \widetilde{W}_V^{(h)} \bar{z}_{ik}^{P_1C_2} \\
\beta_{ijk}^{(h)} &= \text{softmax}_k \left( \frac{\left(\tilde{q}_{ij}^{(h)}\right)^{\text{T}} \tilde{k}_{ik}^{(h)}}{\sqrt{d_h}} g\left(d_{jk}^{(2)}\right) + M_k^{(2)} \right)
\end{aligned}
\tag{5}
$$

where $d_{jk}^{(2)}$ denotes the spatial distance between residues $j$ and $k$ in chain 2, and $\sigma_d = 8$ Å. To account for the spatial proximity of residues $j$ and $k$, a Gaussian function of their intra-chain distance $g\left(d_{jk}^{(2)}\right) = \exp\left[-\frac{\left(d_{jk}^{(2)}\right)^2}{2\sigma_d^2}\right]$ was used to modulate the attention logits. The queries are recomputed from the updated patch–patch representation following triangle cross-attention. The query, key, and value projections are independent of those in Eq. (3). The patch–patch representation is subsequently updated as below,

$$z_{ij}^{P_1P_2} \leftarrow z_{ij}^{P_1P_2} + \text{Dropout}\left\{ W_o^{\text{self}} \left[ \begin{matrix} H \\ \| \\ h=1 \end{matrix} \left( \sum_{k=1}^{L} \beta_{ijk}^{(h)} v_{ik}^{(h)} \right) \odot \sigma \left( W_g^{\text{self}} \bar{z}_{ij}^{P_1P_2} \right) \right] \right\} \tag{6}$$

In the opposite direction, $\mathrm{z}_{\mathrm{kj}}^{\mathrm{C_1P_2}}$ provides the keys and values, and the attention logits are modulated by the intra-chain distance $\mathrm{d}_{\mathrm{ik}}^{(1)}$ in chain-1.

*Transition block*: Finally, a residual feedforward network independently transforms the representation of each residue pair as in Eq.(7). The two linear transformations expand the feature dimension from 256 to 1024 channels and subsequently reduce it to 256 channels.

$$z_{ij}^{P_1P_2} \leftarrow z_{ij}^{P_1P_2} + W_2 \text{GELU}\left( W_1 \bar{z}_{ij}^{P_1P_2} \right) \tag{7}$$

*Integration with the encoder and contact prediction*: DuoPro comprises a five-layer dual-stream node encoder and 25 triangle-aware layers. One triangle-aware layer is incorporated into each of the first four encoder layers. At each of these layers, the five pairwise representations are reconstructed from the updated node embeddings, and the patch–patch representation from the preceding layer is incorporated through a residual connection. The updated $z^{P_1P_2}$ is subsequently used to refine the node embeddings of both patches through pair-to-patch cross-attention.

Following the fifth encoder layer, the five pairwise representations are reconstructed from the final node embeddings and processed by the remaining 21 triangle-aware layers. A masked two-dimensional convolutional network (256→64→32→1), followed by a sigmoid function, converts the final $z^{P_1P_2}$ into patch-level contact probabilities. Predictions for residue pairs appearing in multiple patches are averaged to reconstruct the full-chain contact map. Residue pairs not covered by any patch pair are assigned a probability of zero.

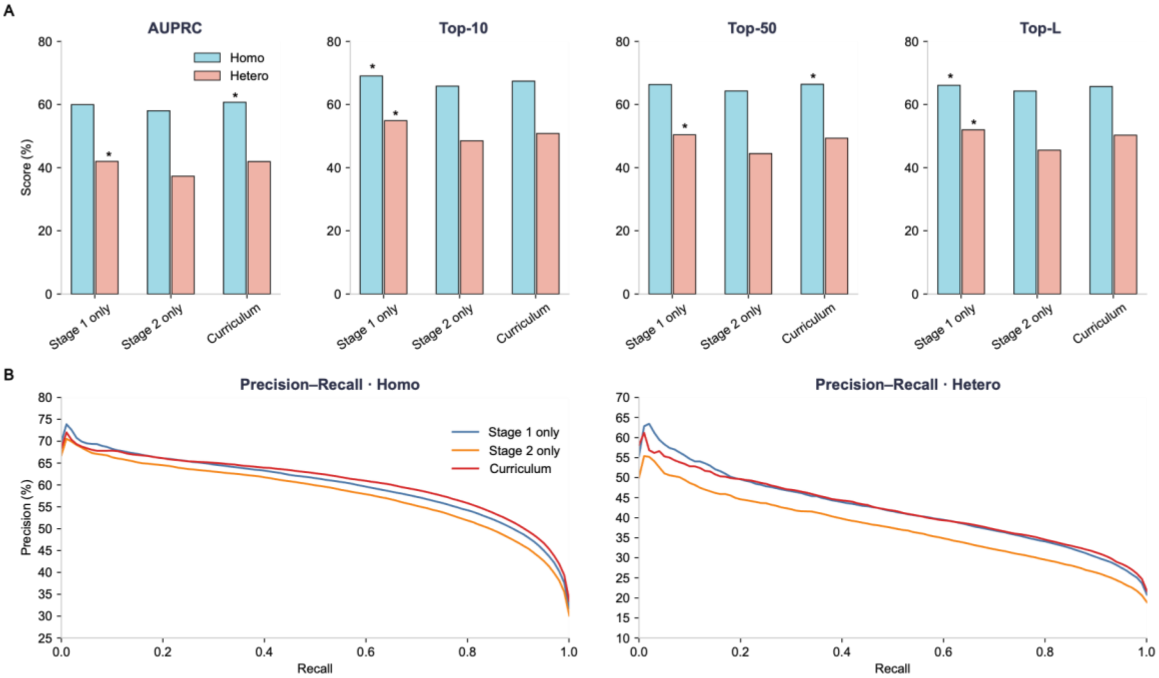


**Figure S1. Comparison of performance of three different training strategies on the interface residue subset of Test270. A.** Comparison across three training strategies. Asterisks indicate the best-performing setting. **B.** Precision–recall (PR) curves of three training strategies.

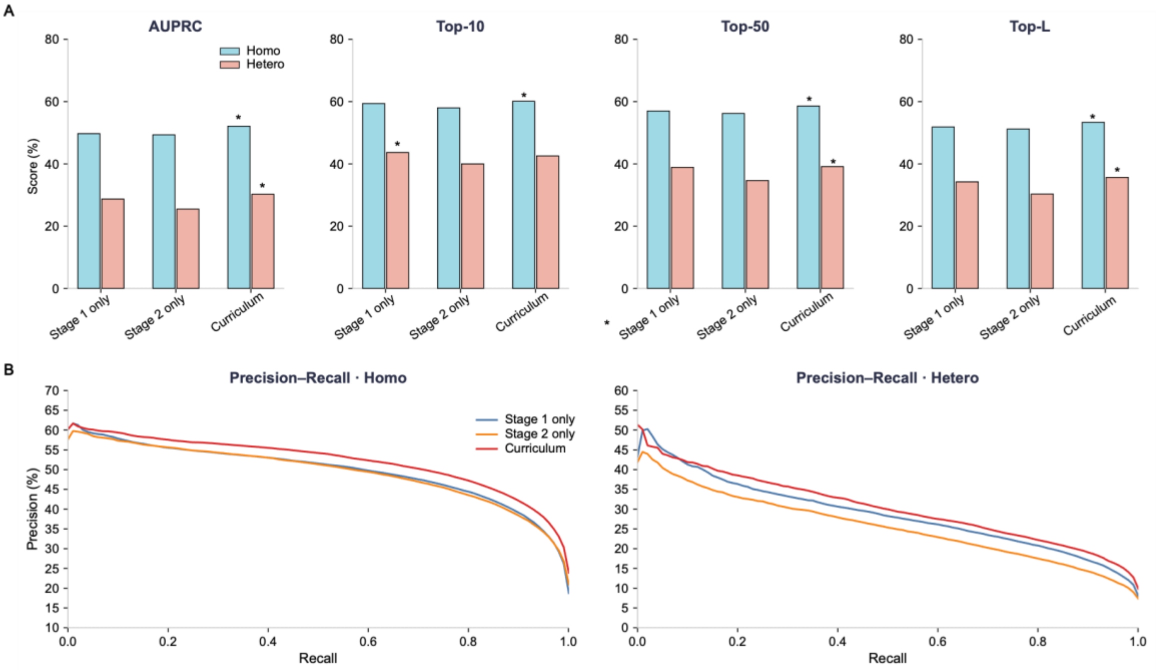


**Figure S2. Comparison of performance of three different training strategies on the full-chain residue subset of Test270. A.** Comparison across three training strategies. Asterisks indicate the best-performing setting. **B.** Precision–recall (PR) curves of three training strategies.

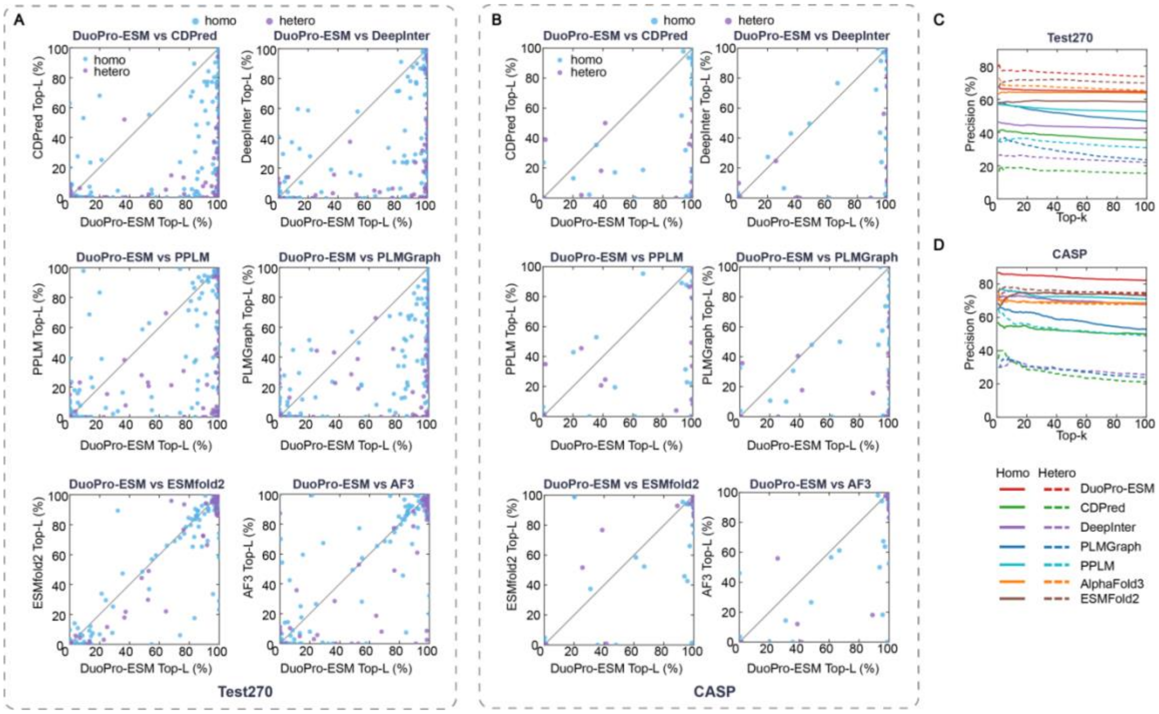



**Figure S3. Comparison between DuoPro-ESM and other models on test270. A, B.** Per-sample scatter plot comparison of DuoPro-ESM and other competing models on Test270 (**A**) and CASP58 (**B**) dataset. **C.** Comparison in top-k precision of DuoPro-ESM with other models on Test270 (**C**) and CASP58 (**D**) dataset.

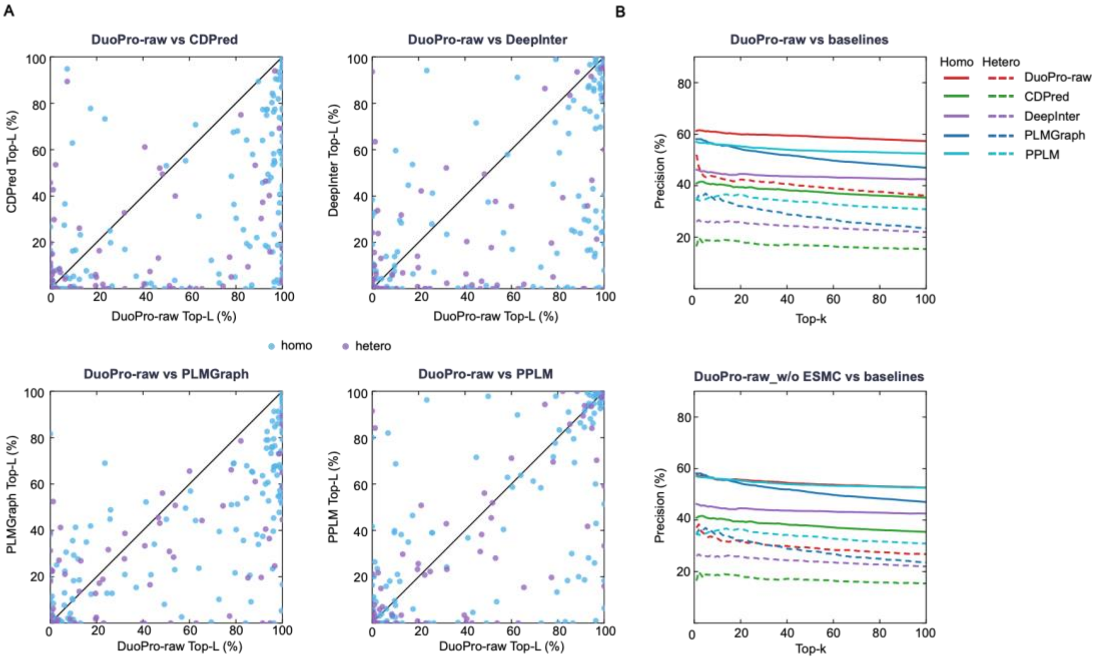


**Figure S4. Comparison between DuoPro-raw and other models on test270. A.** Per-sample scatter plot comparison of DuoPro-raw and other competing models on Test270 dataset. **B.** Comparison in top-k precision of DuoPro-raw (top) and DuoPro-raw_w/o ESMC (bottom) with other models on Test270.

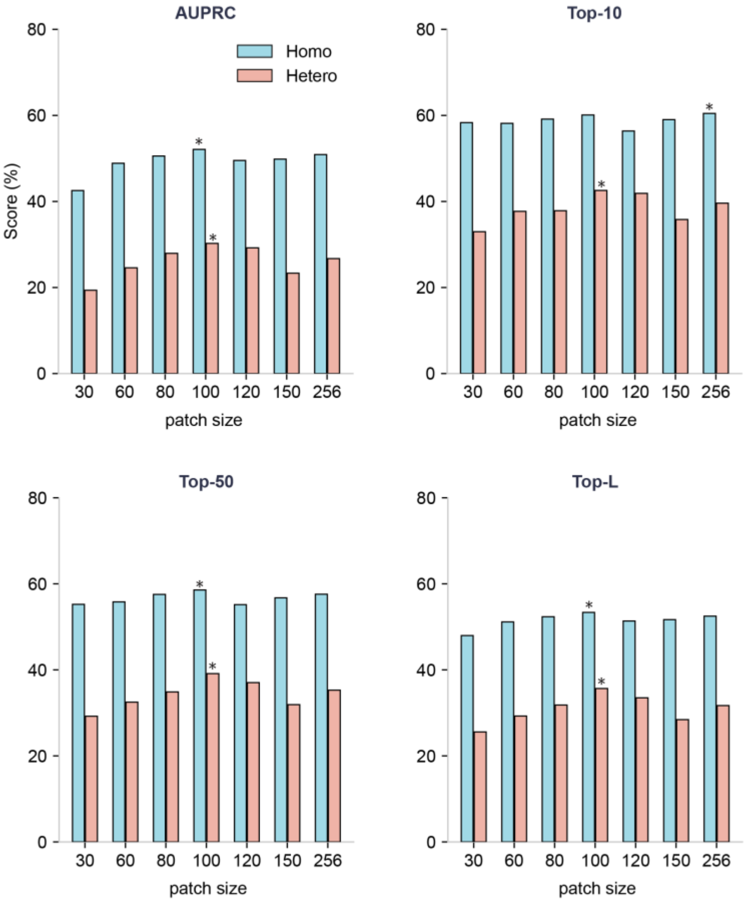


**Figure S5. Detailed comparison of DuoPro-raw performance across different patch sizes on Test270 dataset**.
